# MetaAlign: A multimodal foundation model for microbiome representation learning and host phenotype prediction

**DOI:** 10.64898/2026.12.04.771530

**Authors:** Fengyun Zhang, Zhongyan Zhao, Kaimiao Hu, Yuan He, Changming Sun, Degan Zhang, Leyi Wei, Ran Su

## Abstract

The gut microbiome is associated with host health and disease pathogenesis, providing a valuable basis for microbiome-based disease diagnosis and treatment response prediction. However, existing microbiome representation learning approaches have yet to fully exploit the complementary information encoded in taxonomic composition and functional pathways, limiting the joint characterization of microbial community structure and functional potential. Here, we present MetaAlign, a multimodal microbiome foundation model pretrained on 21,024 human gut metagenomic samples. MetaAlign employs a dual-branch transformer-based architecture to jointly encode taxonomic composition and functional pathway profiles through modality-specific masked pretraining and a unidirectional-guided cross-modal alignment strategy. Benchmark evaluations demonstrate that MetaAlign outperforms the single-modality foundation models MGM across six binary classification tasks, achieving an AUROC of 0.9521 for discriminating inflammatory bowel disease from other diseases. Specifically, MetaAlign identified microbiome features associated with immune checkpoint inhibitor treatment response, including *Lactococcus, Lachnoclostridium, Hungatella*, and *Veillonella*, as well as age-associated features such as *Faecalibacterium* and *Akkermansia*, consistent with previously reported microbiome signatures. By integrating self-supervised multimodal pretraining with downstream task-specific fine-tuning, MetaAlign establishes a foundation for applying microbiome foundation models to precision disease diagnosis, treatment response prediction, and host phenotype assessment.

## Introduction

The gut microbiome is an important microbial ecosystem in the human body that contributes to host metabolism, immune regulation, and the progression of various diseases^[1–3]^. The rapid accumulation of human microbiome data through large-scale metagenomic sequencing has provided valuable resources for characterizing health and disease states at the community level^[4, 5]^. For example, metagenomic studies have linked the abundance of *Akkermansia muciniphila* and *Faecalibacterium prausnitzii* to tumor response in patients receiving anti-PD-1 therapy^[6, 7]^. However, the reproducibility of such candidate microbial biomarkers across independent cohorts remains limited^[8, 9]^. Moreover, strains within the same species can differ substantially in their functional potential, further complicating the biological interpretation of species-level associations. Thus, focusing on individual microbial features or taxonomic profiles alone may not fully capture the complex relationships between the microbiome and host phenotypes.

Metagenomic data contain information at different levels, including microbial taxonomy and functional pathways. Taxonomy can be used to describe community structure, such as defining enterotypes and enterosignatures^[10, 11]^, and to further learn latent representations of microbial communities^[12, 13]^. Functional pathways complement taxonomic features by describing the functions that microbial communities can perform at the metabolic level^[5, 14]^. Functional redundancy is widespread in the human microbiome: different microbial compositions may produce similar functions, while the same taxonomic units may carry different functional potentials^[15]^. Therefore, integrating taxonomic composition and functional pathways enables a joint characterization of microbial community structure and functional potential.

Many microbiome studies of human diseases focus on task-specific learning, in which models are trained separately for individual diseases or phenotypes. This paradigm motivates the development of transferable microbiome representations that can support diverse downstream tasks. In recent years, foundation models and self-supervised learning have been introduced into microbiome representation learning to learn transferable microbiome representations from large-scale unlabeled data^[13, 16–18]^. These approaches follow the pretraining–fine-tuning paradigm used in natural language processing and computer vision, learning generalizable representations of microbial communities from large-scale unlabeled data and reducing the reliance on task-specific labeled data. However, existing microbiome foundation models have primarily focused on taxonomic features, leaving the joint representation of taxonomic composition and functional pathways largely unexplored. Therefore, it is important to leverage taxonomic composition and functional pathways in large-scale unlabeled microbiome data to learn general microbiome representations that can be transferred across different clinical settings.

In this study, we developed MetaAlign, a transformer-based multimodal microbiome representation learning framework that jointly learns taxonomic and functional pathway information through dual-branch masked pretraining and a unidirectional-guided cross-modal alignment strategy. MetaAlign was pretrained on 21,024 human gut metagenomic samples and transferred to different clinical prediction tasks through downstream fine-tuning. We evaluated MetaAlign through representation analysis and downstream clinical prediction tasks, including disease classification, immune checkpoint inhibitor (ICI) response prediction, and host age regression. MetaAlign outperformed the single-modality variants of the Microbial General Model (MGM)^[12]^, including MGM-Taxonomy and MGM-Pathways, across multiple downstream classification tasks. Further interpretability analyses revealed that highly attended taxonomic and functional pathway features were consistent with microbiome features previously associated to these phenotypes. In ICI response prediction, MetaAlign highlighted *Lactococcus* as a responder-associated feature, while *Lachnoclostridium, Hungatella*, and *Veillonella* were associated with non-response. In host age regression, *Faecalibacterium* and *Akkermansia* showed high predictive contributions, with changes in their abundance associated with lower and higher predicted age, respectively. These results highlight the potential of the multimodal microbiome foundation model MetaAlign for cross-phenotype microbiome representation and applications in microbiome-based precision medicine.

## Results

### Microbiome tokenization and model architecture

We developed MetaAlign, a multimodal representation learning framework for the human gut microbiome that jointly learns taxonomic and functional pathway representations. Pretrained on 21,024 human gut metagenomic samples, MetaAlign integrates dual-branch masked pretraining with unidirectional-guided cross-modal alignment to jointly learn representations of microbial taxonomy and functional pathway abundance. The overall workflow of this study is shown in Fig. 1a and comprises three stages: data preprocessing, pretraining representation, and downstream task fine-tuning. Inspired by language foundation models, we converted abundance features into structured token sequences, which were encoded into model-learnable discrete representations (Fig. 1b). On this basis, MetaAlign employed a dual-branch architecture to learn taxonomic and functional pathway representations through modality-specific masked pretraining, while a unidirectional cross-modal alignment module established a shared representation space between the two modalities (Fig. 1c). Following pretraining, MetaAlign was fine-tuned on multiple clinical classification and regression tasks to evaluate its transferability across disease classification, ICI response prediction, and host age prediction.

**Fig. 1:**
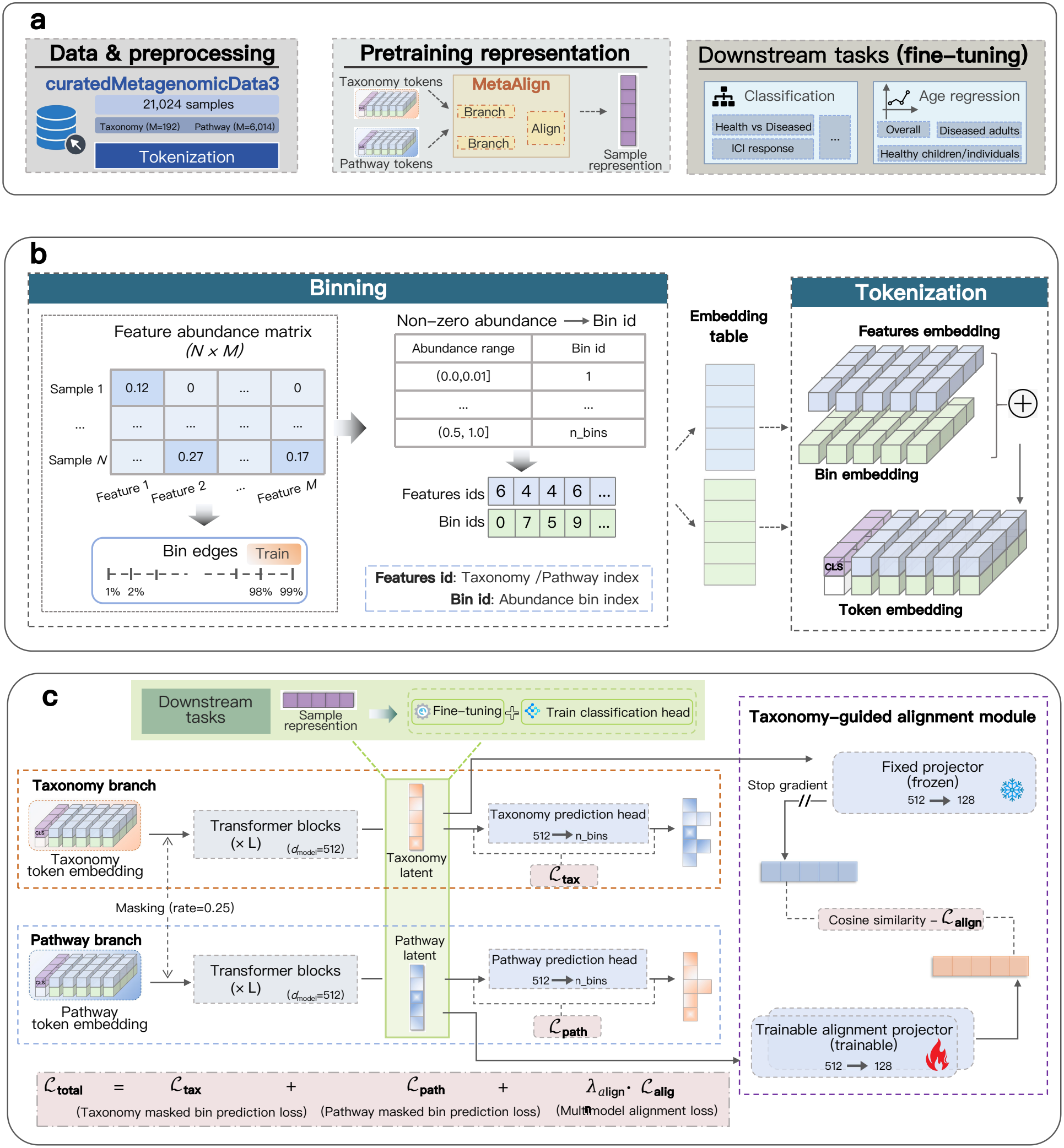
Overview of the MetaAlign framework. **a**, Overall workflow of MetaAlign, comprising data & preprocessing, pretraining representation, and downstream task. **b**, Discretization of continuous taxonomic and functional pathway abundances into structured token sequences. **c**, Architecture of MetaAlign, consisting of dual-branch masked pretraining and taxonomy-guided alignment module for multimodal representation learning.

#### A large-scale multimodal gut microbiome dataset for pretraining

We constructed the pretraining dataset using the publicly available human metagenomic resource curatedMetagenomicData version 3 (cMD3)^[5]^. cMD3 integrates uniformly processed metagenomic profiles from multiple research cohorts across different countries and provides standardized taxonomic and functional pathway information. We retained gut-derived (stool) metagenomic samples and applied quality control to taxonomic and functional pathway profiles. Microbial taxa and functional pathways detected in at least 10% of samples were retained for model pretraining. The retained taxonomic and functional pathway features were represented as sample-wise relative abundances. The taxonomic relative abundances and functional pathway abundances were further multiplied by 100 and 10, respectively, to avoid the influence of extremely small numerical values during model optimization.

After data preprocessing, the final pretraining dataset comprised 21,024 samples, including 192 bacterial species-level taxonomic abundance features and 6,014 pathway abundance features.

#### Encoding microbiome abundances into tokens

Inspired by discretization strategies used in language models such as scGPT^[19]^, we transformed continuous relative abundances into discrete abundance bins (Fig. 1b). We determined the bin edges from the distribution of non-zero abundances in the training set and assigned each continuous abundance value to the corresponding bin. Each microbial feature was then represented by a feature index and an abundance bin index. The feature index identifies the corresponding microbial taxon or functional pathway, whereas the abundance bin index encodes its relative abundance level within each sample. These two indices were mapped into learnable embeddings and combined to generate the final microbial token embedding. For each sample, all feature tokens were concatenated with a learnable [CLS] token to form the input sequence. The MetaAlign model uses self-attention to capture contextual relationships among microbial features and learn context-aware microbiome representations.

#### MetaAlign architecture

MetaAlign uses a dual-branch transformer architecture, in which taxonomic and functional pathway abundance features are separately encoded into structured token sequences and modeled through masked bin prediction objectives to learn modality-specific representations (Fig. 1c). To capture cross-modal relationships, we further developed a taxonomy-guided alignment module. The taxonomic latent representation is projected by a frozen projector and used as the alignment target, whereas the functional pathway latent representation is mapped by a trainable projector and aligned with the target using cosine similarity. A stop-gradient operation is applied to the taxonomic branch to prevent the taxonomic representation from being updated by the functional pathway modality during alignment optimization. The overall pretraining objective combines the taxonomic and pathway masked bin prediction losses with a weighted cross-modal alignment loss. After pretraining, we fine-tuned MetaAlign on multiple downstream tasks to evaluate its transferability.

### MetaAlign learns structure-preserving microbiome representations

To evaluate sample-level relationships in the learned representations, we compared feature distributions and geometric structures before and after model encoding (Fig. 2). We first visualized the original input features and MetaAlign latent representations using t-distributed stochastic neighbor embedding (t-SNE)^[20]^. As shown in Fig. 2a, the raw feature space exhibited dispersed distributions for both taxonomic and functional pathway features, with limited local organization among samples, whereas the latent representations showed more compact sample distributions for both modalities. The concatenated representation further integrated information from the two microbial modalities, resulting in a more continuous and organized arrangement of samples in the latent space.

**Fig. 2:**
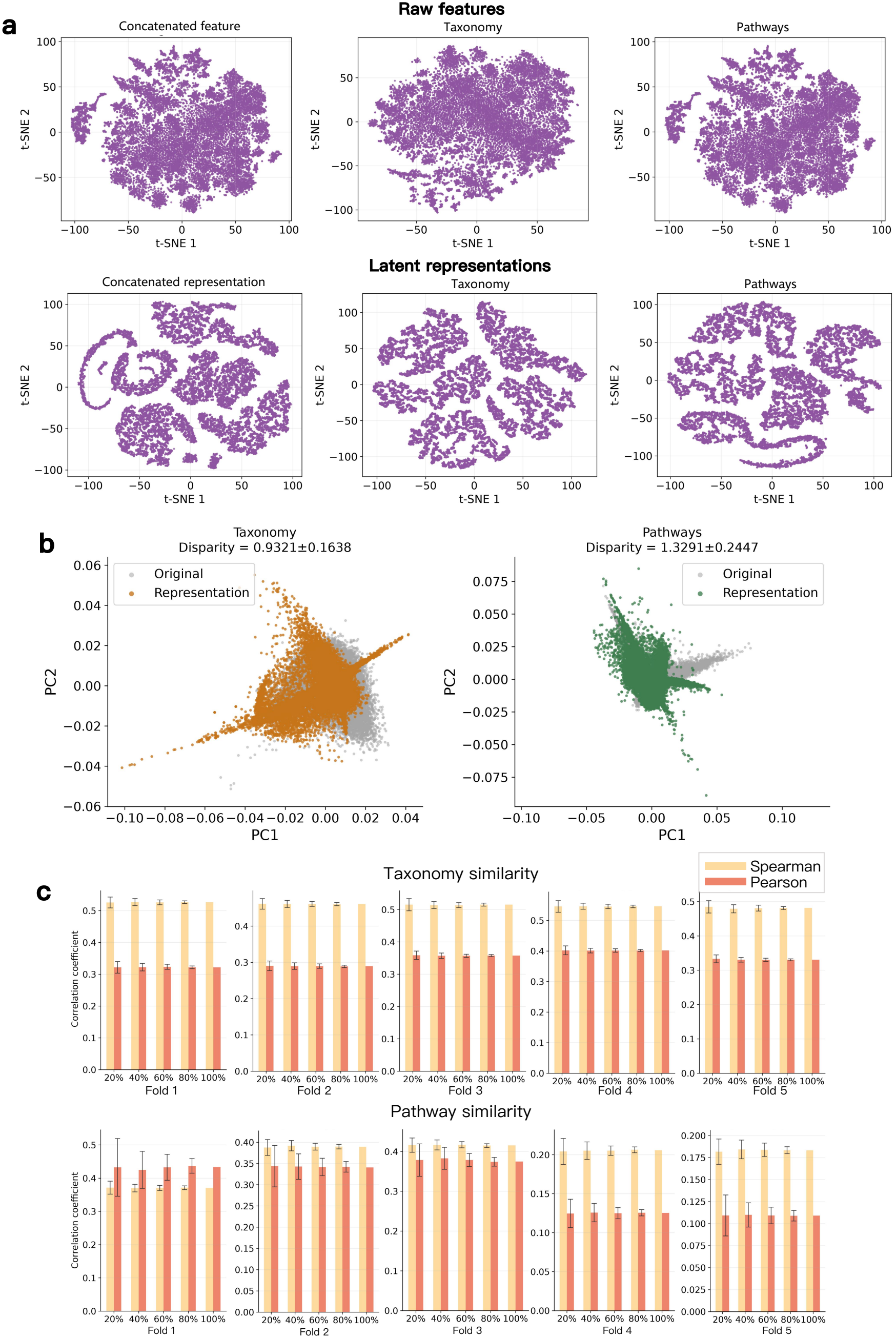
Preservation of sample-level structure in MetaAlign representations. **a**, t-SNE visualization of raw and MetaAlign latent representations for taxonomic, functional pathway, and concatenated features. **b**, Procrustes disparity between raw and latent representation spaces. **c**, Pearson and Spearman correlations of sample similarity matrices across different sampling proportions.

We next quantified the geometric consistency between the raw feature spaces and the learned latent representation spaces using Procrustes analysis^[21]^. Procrustes disparity measures the structural difference between two spaces after optimal rotation, scaling, and translation. The taxonomic representation showed a disparity of 0.9321, whereas the functional pathway representation showed a disparity of 1.3291 (Fig. 2b). The lower disparity observed for the taxonomic representation indicates that MetaAlign retained the sample-level structure of microbial taxonomic composition more closely during representation learning.

We further assessed the consistency of sample relationships across different sampling proportions. We randomly subsampled samples at different proportions (20%, 40%, 60%, 80%, and 100%) and calculated Pearson and Spearman correlations between the sample similarity matrices derived from the raw feature spaces and the latent spaces (Fig. 2c). For the taxonomic representation, Spearman correlations ranged from 0.48 to 0.53 and Pearson correlations from 0.32 to 0.40 across sampling conditions. For the functional pathway representation, Spearman and Pearson correlations ranged from 0.18 to 0.44 and 0.11 to 0.39, respectively. These correlations across sampling proportions indicate that MetaAlign maintains consistency in sample relationships between the raw feature spaces and the learned latent spaces across different sampling sizes.

Overall, these results show that MetaAlign generates structured latent representations while retaining the geometric organization and relative relationships of the original microbiome feature spaces. The consistency of sample-level relationships across different sampling proportions further demonstrates the sampling stability of the learned representations, providing a reliable feature basis for downstream tasks.

### Identification of microbiome features associated with ICI response

We next investigated the ability of MetaAlign to distinguish diverse clinical phenotypes, an important step toward applying microbiome foundation models to precision diagnosis and treatment-response prediction. Increasing evidence has linked the gut microbiome to a broad range of clinical phenotypes, including disease status, disease subtypes, and response to ICI therapy. We first fine-tuned the pretrained MetaAlign model on six binary classification tasks, including health versus disease status, ICI response, IBD versus healthy status, IBD versus other disease states, age stratification, and Crohn’s disease (CD) versus ulcerative colitis (UC) subtype classification. MetaAlign achieved discriminative performance across these tasks (Fig. 3a), with AUROC values of 0.8116 ± 0.0138, 0.6642 ± 0.0640, 0.9263 ± 0.0096, 0.9521 ± 0.0032, 0.8210 ± 0.0075, and 0.8242 ± 0.0246, respectively.

**Fig. 3:**
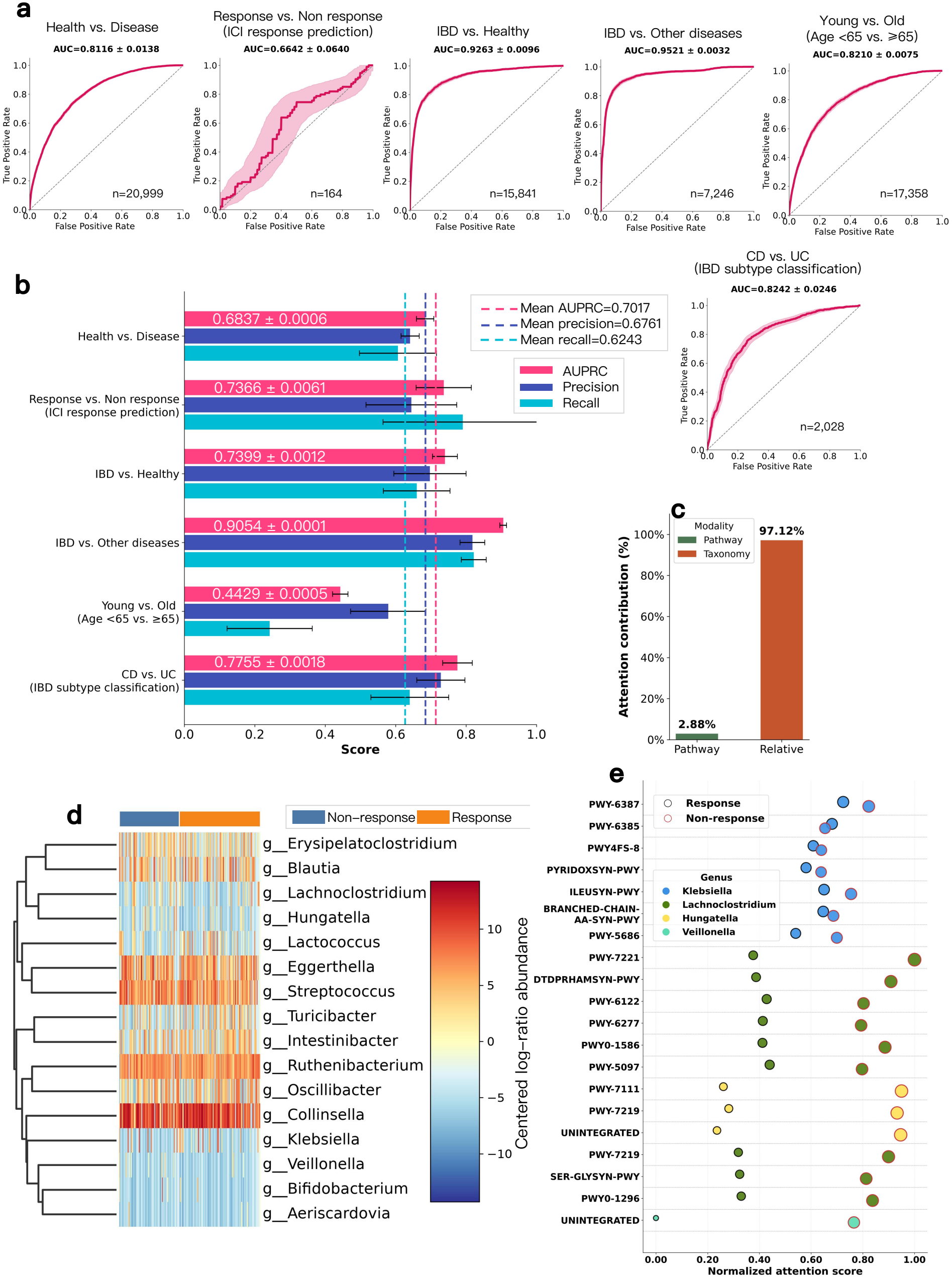
MetaAlign enables binary phenotype classification and ICI response biomarker identification. **a**,**b**, Classification performance of MetaAlign across six binary classification tasks; *n* denotes the number of samples. **c**, Modality contribution distribution of taxonomic and functional pathway features in ICI response prediction. **d**, Abundance of the top 20 taxonomy features in ICI responders and non-responders (aggregated at the genus level). **e**, Attention scores of the top 20 functional pathway features in ICI responders and non-responders.

We compared MetaAlign with two unimodal baseline models, MGM-Pathways and MGM-Taxonomy, which were pretrained on the same dataset. As shown in Table 1, MetaAlign achieved higher AUROC values than both unimodal baselines across all six tasks. The most pronounced improvement was observed for the IBD versus other diseases task, representing increases of approximately 0.12 and 0.07 over MGM-Pathways and MGM-Taxonomy, respectively. For the IBD versus healthy task, MetaAlign similarly achieved an AUROC of 0.9263 ± 0.0096. Notably, the two IBD-related tasks with relatively high AUROC values involved 15,841 and 7,246 samples, respectively, whereas the ICI response prediction task included only 164 samples and yielded an AUROC of 0.6642 ± 0.0640 (Fig. 3a). Although the limited sample size of the ICI response prediction task may increase the variability of model performance across folds, MetaAlign still outperformed both baselines on this task.

**Table 1:** Comparison of MetaAlign with MGM-Pathways and MGM-Taxonomy across six downstream tasks. Best results per task and metric are shown in bold. Values are reported as mean ± standard deviation.

| **Tasks** | **Models** | **AUROC** | **AUPRC** | **Precision** | **Recall** |
|---|---|---|---|---|---|
| Health vs. Disease | Ours | **0.8116 ± 0.0138** | **0.6837 ± 0.0006** | 0.6411 ± 0.0007 | **0.6064 ± 0.0119** |
|  | MGM-Pathways | 0.7290 ± 0.0091 | 0.5544 ± 0.0076 | 0.5914 ± 0.0119 | 0.3682 ± 0.0094 |
|  | MGM-Taxonomy | 0.7525 ± 0.0065 | 0.6053 ± 0.0149 | **0.6421 ± 0.0288** | 0.3743 ± 0.0138 |
| Response vs. Non response<br>(ICI response prediction) | Ours | **0.6642 ± 0.0640** | **0.7366 ± 0.0061** | **0.6447 ± 0.0165** | 0.7908 ± 0.0513 |
|  | MGM-Pathways | 0.5501 ± 0.0641 | 0.6179 ± 0.0547 | 0.5879 ± 0.0847 | 0.8618 ± 0.1681 |
|  | MGM-Taxonomy | 0.5958 ± 0.0695 | 0.6489 ± 0.0751 | 0.5784 ± 0.0562 | **0.9099 ± 0.0561** |
| IBD vs. Healthy | Ours | **0.9263 ± 0.0096** | **0.7399 ± 0.0012** | 0.6974 ± 0.0105 | **0.6598 ± 0.0090** |
|  | MGM-Pathways | 0.8315 ± 0.0124 | 0.5229 ± 0.0194 | 0.7010 ± 0.0292 | 0.3010 ± 0.0170 |
|  | MGM-Taxonomy | 0.8793 ± 0.0162 | 0.6393 ± 0.0265 | **0.7588 ± 0.0183** | 0.3940 ± 0.0222 |
| IBD vs. Other diseases | Ours | **0.9521 ± 0.0032** | **0.9054 ± 0.0001** | **0.8181 ± 0.0012** | **0.8217 ± 0.0012** |
|  | MGM-Pathways | 0.8315 ± 0.0124 | 0.5229 ± 0.0194 | 0.7010 ± 0.0292 | 0.3010 ± 0.0170 |
|  | MGM-Taxonomy | 0.8793 ± 0.0162 | 0.6393 ± 0.0265 | 0.7588 ± 0.0183 | 0.3940 ± 0.0222 |
| Young vs. Old<br>(Age <65 vs. ≥65) | Ours | **0.8210 ± 0.0075** | **0.4429 ± 0.0005** | 0.5790 ± 0.0115 | **0.2425 ± 0.0146** |
|  | MGM-Pathways | 0.7305 ± 0.0092 | 0.3011 ± 0.0210 | 0.5136 ± 0.1181 | 0.0295 ± 0.0090 |
|  | MGM-Taxonomy | 0.7732 ± 0.0151 | 0.3599 ± 0.0244 | **0.5882 ± 0.0467** | 0.0567 ± 0.0142 |
| CD vs. UC<br>(IBD subtype classification) | Ours | **0.8242 ± 0.0246** | **0.7755 ± 0.0018** | **0.7284 ± 0.0047** | **0.6402 ± 0.0122** |
|  | MGM-Pathways | 0.6932 ± 0.0239 | 0.6394 ± 0.0478 | 0.6100 ± 0.0509 | 0.4765 ± 0.0379 |
|  | MGM-Taxonomy | 0.7372 ± 0.0184 | 0.6666 ± 0.0304 | 0.6501 ± 0.0196 | 0.5341 ± 0.0599 |

In Fig. 3b, we further evaluated area under the precision–recall curve (AUPRC), precision, and recall to characterize MetaAlign’s ability to identify positive-class samples. AUPRC measures the trade-off between precision and recall across different classification thresholds and provides a more direct assessment of positive-class recognition in tasks with imbalanced class distributions. MetaAlign similarly achieved higher AUPRC values than both baselines across all six tasks (Table 1). Notably, MetaAlign achieved an AUPRC of 0.7366 ± 0.0061 for ICI response prediction (Fig. 3b), substantially outperforming both unimodal baselines in identifying positive samples.

Previous studies have shown that gut microbial communities with immunostimulatory properties are associated with response to ICI therapy^[22]^. We therefore further examined the microbiome features associated with ICI response captured by MetaAlign. First, we compared the relative contributions of taxonomic and functional pathway modalities based on attention scores (Fig. 3c). Taxonomic features accounted for 97.12% of the total attention contribution, whereas functional pathway features accounted for 2.88%. Taxonomic features accounted for 97.12% of the attention contribution, whereas functional pathway features contributed only 2.88%. The result indicate that, the predictive signals captured by the model were primarily derived from microbial taxonomic feature. Notably, MetaAlign jointly modeled taxonomic and functional information during pretraining, while the downstream contribution distribution revealed that different modalities contributed unequally to specific clinical phenotypes (Supplementary Fig. 1).

We ranked microbial features based on their attention scores and selected the top 20 features for further analysis. At the genus level, features assigned to the same genus were aggregated, and their raw abundance distributions were compared between ICI responders and non-responders (Fig. 3d). We found that *Lactococcus* was more enriched in the responder group. Previous studies have shown that *Lactococcus lactis* GEN3013 can inhibit tumor growth and enhance the therapeutic efficacy of oxaliplatin and PD-1 blockade, while promoting the infiltration of immune cell populations, including CD4^+^ T cells, CD8^+^ effector T cells, and NK cells, within the tumor microenvironment^[23]^.

We also examined functional pathway features to characterize their associations with ICI response. Similarly, we selected the top 20 microbial functional pathway features based on their attention scores and calculated their normalized attention scores in the responder and non-responder groups separately. As shown in Fig. 3e, functional pathway features associated with *Lachnoclostridium, Hungatella* and *Veillonella* received higher attention scores in the non-responder group. Meanwhile, these genera also showed a certain trend toward enrichment in the non-responder group in Fig. 3d. Previous studies have reported associations between these microbial taxa and poorer clinical outcomes or immunotherapy-related phenotypes. For example, higher abundance of *Lachnoclostridium* has been associated with shorter progression-free survival (PFS) and poorer immunotherapy-related outcomes in patients with cancer^[24, 25]^. Enrichment of *Hungatella* has also been associated with cachexia and adverse clinical outcomes^[26, 27]^. In addition, *Veillonella*, a bacterium with potential pro-inflammatory characteristics, has been associated with disease progression, metastasis, and poorer prognosis across multiple cancer studies^[28, 29]^. These findings suggest that the functional pathway features highlighted by MetaAlign are associated with microbial taxa previously linked to unfavorable clinical outcomes. In contrast, functional pathways associated with *Klebsiella* showed similar attention scores across response groups (Fig. 3e), consistent with the similar taxonomic abundance distributions observed in Fig. 3d.

Overall, our results indicate that the microbiome representations learned by MetaAlign support downstream prediction across diverse clinical phenotypes. In the ICI response prediction task, the fine-tuned representations highlighted microbiome features associated with treatment response. Taxonomic composition and functional pathway-level attention patterns showed consistent trends between the two groups. Moreover, the highly attended microbial features showed concordance with previously reported microbial features associated with immunotherapy-related outcomes.

### Multi-disease classification and potential overlap in microbiome signatures

Recent studies increasingly link the gut microbiome to the development and progression of multiple diseases^[30–32]^. However, substantial overlap in microbiome features across diseases makes it challenging to distinguish disease types. We first fine-tuned MetaAlign to distinguish colorectal cancer (CRC), melanoma, and adenoma and identify microbial features associated with cancer type. In Fig. 4a, MetaAlign achieved area under the curves (AUCs) of 0.8344, 0.7323, and 0.5880 for melanoma, CRC and adenoma, respectively. The lower AUC for adenoma may suggests greater overlap in microbiome features between adenoma and the other two disease types.

**Fig. 4:**
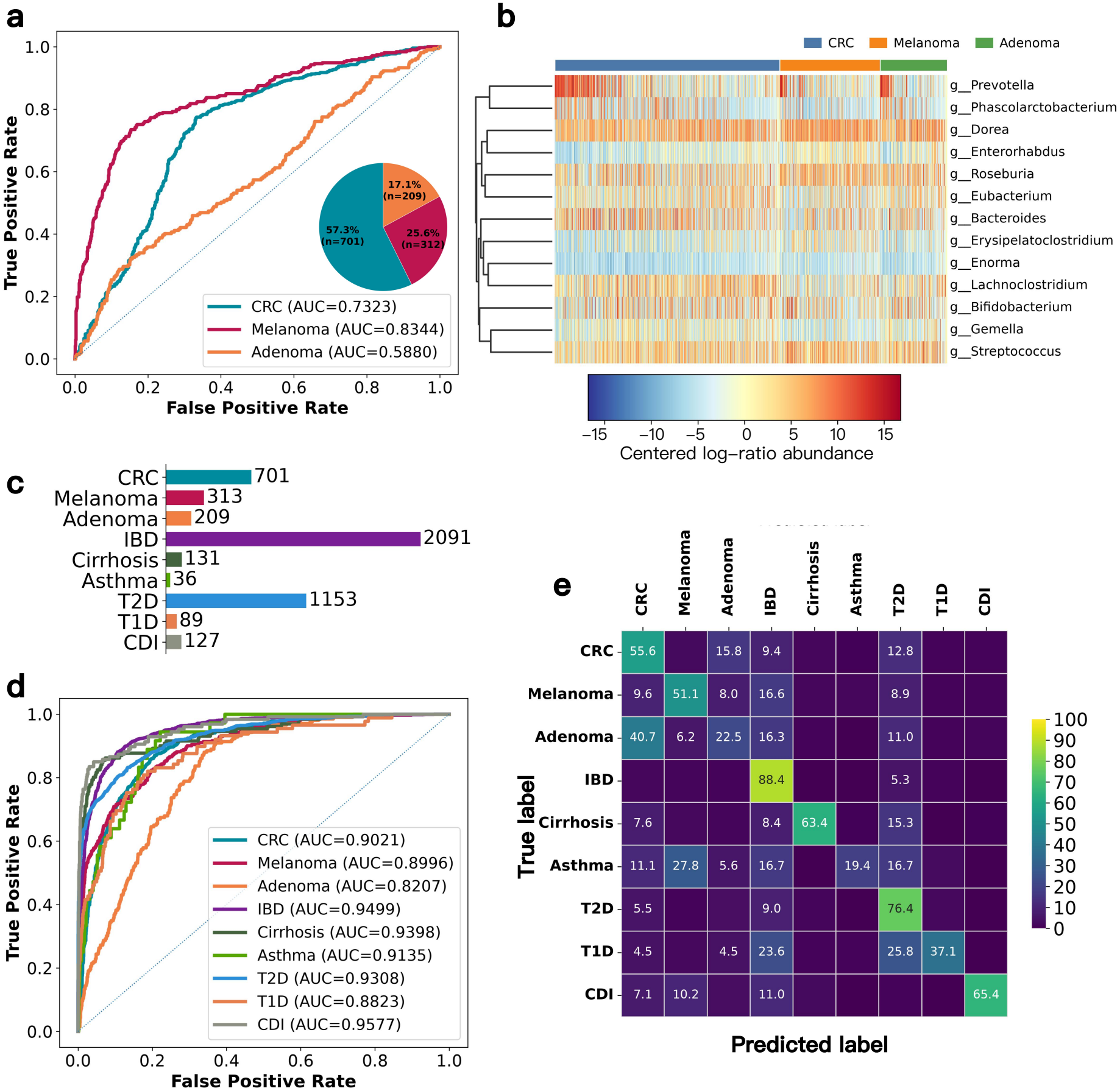
Multiclass disease classification. **a**, Classification performance of MetaAlign across three cancer types. **b**, Abundance distribution of the top microbial features across three cancer types (aggregated at the genus level). **c**, Number of samples for the nine disease types included in the multiclass classification task. **d**, Classification performance of MetaAlign across nine disease types. **e**, Confusion matrix showing the distribution of correct and incorrect predictions across the nine disease types.

We next examined the abundance distributions of model-attended microbial features across the three cancer types at the genus level (Fig. 4b). Several genera showed distinct abundance patterns across cancer groups. *Erysipelatoclostridium* and *Gemella*, for example, showed relatively higher abundance in CRC. Previous studies have reported higher levels of *Erysipelatoclostridium ramosum* in faecal samples from patients with CRC, where it can act as an opportunistic pathogen in immunocompromised hosts^[33]^. Similarly, *Gemella morbillorum* has been implicated as a CRC-associated pro-tumorigenic bacterium and can promote colorectal cancer development and progression through host-cell invasion and multiple signalling pathways^[34]^. *Phascolarctobacterium* also showed relatively higher abundance in both CRC and adenoma. Previous studies have reported a consistent association between *Phascolarctobacterium succinatutens* and colorectal adenoma and CRC. *Phascolarctobacterium succinatutens* utilizes succinate and produces propionate in the gut, potentially reflecting differences in succinate utilization and short-chain fatty acid metabolism across disease states^[35]^. The substantial overlap in microbiome features between adenoma and CRC may therefore contribute to their more challenging discrimination in the multiclass setting.

The analysis was further extended to a multiclass setting encompassing nine diseases. The task included CRC, melanoma, adenoma, IBD, cirrhosis, asthma, T2D, T1D, and CDI, with the number of samples shown in Fig. 4c. MetaAlign achieved robust discriminative performance across the nine disease types (Fig. 4d), with AUCs of 0.9577, 0.9499, and 0.9398 for CDI, IBD, and cirrhosis, respectively, and an AUC of 0.8207 for adenoma. Notably, despite the small numbers of samples for asthma and T1D, MetaAlign achieved AUCs of 0.9135 and 0.8823, respectively. The confusion matrix in Fig. 4e revealed the distribution of predicted classes across disease types. IBD, T2D, CDI, and cirrhosis showed correct prediction proportions of 88.4%, 76.4%, 65.4%, and 63.4%, respectively. Some disease pairs showed more pronounced cross-classification; for example, 15.8% of CRC samples were predicted as adenoma, whereas 40.7% of adenoma samples were predicted as CRC. This observation was consistent with the difficulty in distinguishing CRC from adenoma in the classification of the three cancer types, suggesting that they may share similarity in their microbiome composition.

### Age-associated microbial signatures across populations

The gut microbiome exhibits continuous age-related changes in its composition and functional capacity, which are closely associated with healthy ageing and the risk of age-related diseases^[36]^. Previous studies have shown that age-related features of the gut microbiome can be used to predict host age^[37]^. We treated host age prediction as a regression task to evaluate the age-related information encoded in the microbiome representations learned by MetaAlign. The experiments included all samples with available age information (Overall), diseased samples aged more than 18 years (Diseased adults), healthy samples aged 18 years or younger (Healthy children), and all healthy samples (Healthy individuals).

The results showed that MetaAlign predictions were highly correlated with actual age across all four populations (Fig. 5a). Healthy children showed the highest prediction performance, with Pearson, coefficient of determination (*R*^2^), and Spearman correlation coefficients of 0.8451, 0.7092, and 0.7730, respectively. Pearson correlation coefficients reached 0.7992 and 0.7922 in healthy individuals and diseased adults, respectively. The regression scatter plots showed a consistent relationship between predicted and actual age (Fig. 5b). Compared with healthy individuals, diseased adults showed a slightly lower *R*^2^ (0.6064 vs. 0.6330), whereas *R*^2^ increased to 0.7092 in healthy children; the *R*^2^ for overall was 0.5725. These results indicate that the microbiome representations learned by MetaAlign captured age-related biological variation after fine-tuning.

**Fig. 5:**
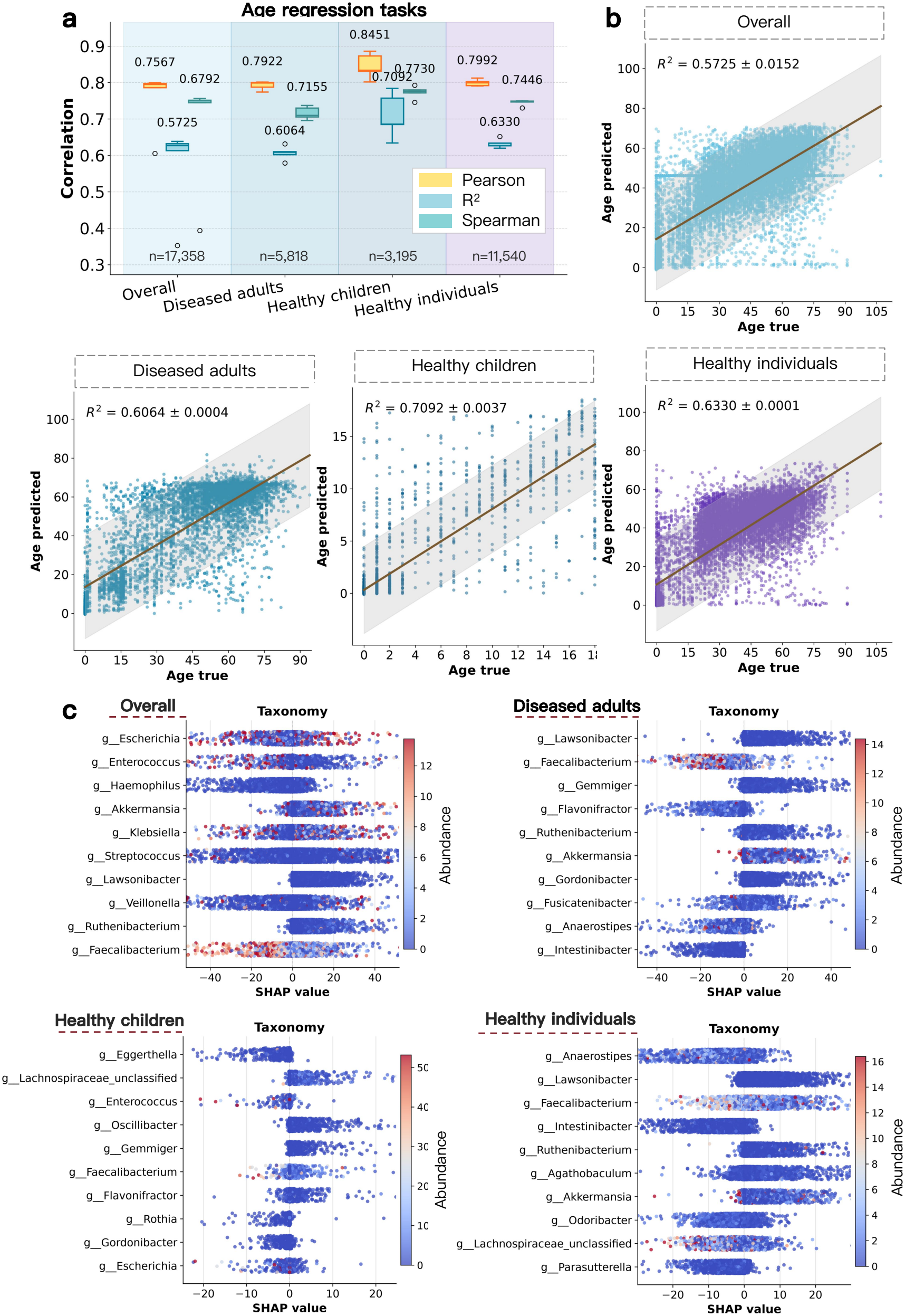
Microbial features associated with host age across different populations. **a**, Pearson, *R*^2^, and Spearman correlation coefficients for age prediction across the four populations; *n* denotes the number of samples in each population. **b**, Regression scatter plots showing the relationship between predicted and actual age. **c**, IG-based feature attribution for genus-level microbial features.

Integrated Gradients (IG) analysis identified key genus-level microbial features that contributed to age prediction (Fig. 5c). In healthy children, genera such as *Eggerthella* and *Enterococcus* showed relatively high contributions, whereas *Faecalibacterium, Akkermansia*, and *Lawsonibacter* contributed more prominently in healthy individuals and diseased adults. Overall, in diseased adults and healthy individuals, *Faecalibacterium* showed negative IG contributions, with higher abundance corresponding to lower predicted age. Previous studies have reported that *Faecalibacterium prausnitzii* is associated with intestinal homeostasis and healthy ageing, and that its abundance decreases with increasing age in some older populations^[38–40]^. In contrast, the genus *Akkermansia* showed high positive IG contributions, with higher abundance corresponding to higher predicted age. Large-scale age-cohort studies have also reported age-related changes in *Akkermansia*, the direction of these changes and their relationship with healthy ageing vary across populations^[38, 40]^. In addition, *Lawsonibacter* and *Ruthenibacterium* showed high positive IG contributions. These results indicate differences in age-associated microbial features across populations.

Collectively, MetaAlign captured age-related variation in the microbiome representations across different populations, with the contributions of different microbial features reflecting age-associated ecological changes across life stages and health states. The genus-level features *Faecalibacterium* and *Akkermansia* identified by IG analysis were consistent with previous studies of age-associated microbiome changes, providing interpretable biological support for the learned representations.

## Discussion

In this study, we developed MetaAlign, a transformer-based framework for multimodal microbiome representation learning that models taxonomic and functional pathway information through dual-branch masked pretraining and a unidirectional-guided cross-modal alignment strategy. To our knowledge, this represents the largest and most comprehensive study of a gut microbiome foundation model for multimodal metagenomic data to date. Pretraining on 21,024 human gut metagenomic samples showed that MetaAlign retained the sample structure of the raw feature space and outperformed unimodal baselines across multiple downstream clinical classification tasks. Furthermore, we demonstrate the generalizability of MetaAlign to ICI response prediction, multiclass disease classification, and host age regression. The two modalities made distinct contributions to model predictions, potentially reflecting the substantial differences in their feature-space dimensionalities. Finally, we observed that features receiving high attention were consistent with previous biological studies and had been associated with relevant diseases or clinical phenotypes.

Given the important role of the gut microbiome in maintaining host physiological homeostasis and in the development and progression of various diseases, identifying clinically relevant microbial features from metagenomic data has become an important direction in microbiome research. The development of microbiome foundation models has provided a new approach to this challenge. Zhang et al. developed MGM^[12]^, which outperformed conventional methods in microbial community classification tasks using genus-level taxonomic data. Building on this line of research, our study integrates taxonomic and functional pathway information to learn multimodal microbiome representations. Taxonomic information characterizes microbial community composition, whereas functional pathway information reflects its potential metabolic and biological functions. Given that different microorganisms may share similar functional capacities, taxonomic and functional pathway information provide complementary perspectives for characterizing microbiome complexity. MetaAlign incorporates taxonomic and functional pathway information into a unified pretraining framework and establishes associations between the two representations through cross-modal alignment.

Microbiome foundation models need to preserve biologically meaningful sample relationships while compressing high-dimensional features. Representation analyses showed that MetaAlign preserved sample similarity relationships in the original feature space under different data-sampling conditions. The taxonomic and functional pathway representations exhibited distinct levels of structural preservation, as reflected by their Procrustes disparities. In downstream evaluations, MetaAlign outperformed unimodal baselines across all six binary classification tasks, demonstrating the value of jointly modeling taxonomic and functional pathway information. In particular, the model achieved strong discriminative performance in IBD-related classification tasks. By contrast, although MetaAlign outperformed both unimodal baselines in ICI response prediction, its overall predictive performance remained relatively limited.

Across multiclass disease classification and host age prediction, we found that the information captured by microbiome representations and its predictive value may vary across clinical phenotypes. In multiclass disease classification, the model distinguished multiple disease states, although predictive performance varied across classes, with particularly notable cross-misclassification between CRC and adenoma. This finding suggests that potential overlap in microbiome features between diseases may affect classification performance. Meanwhile, MetaAlign captured host age-related information across different populations and identified population-specific microbial features contributing to age predictions, highlighting the heterogeneity of age-associated microbiome signatures across host populations. Interpretability analyses further identified microbiome features associated with ICI response and host age. For example, higher *Lactococcus* abundance in responders was consistent with previous studies implicating certain *Lactococcus lactis* GEN3013 in antitumor immune responses. Furthermore, several features associated with *Lachnoclostridium, Hungatella*, and *Veillonella* received higher attention in non-responders, consistent with previous reports linking specific microorganisms to unfavorable clinical outcomes. In addition, IG analysis of age predictions identified features such as *Faecalibacterium* and *Akkermansia* as important contributors.

This study has several limitations that should be addressed in future work. First, MetaAlign was pretrained on a large-scale dataset of human gut metagenomes, its applicability to other microbiome niches and different sequencing workflows remains to be validated. Future studies could extend the evaluation to independent cohorts with broader geographic and population representation, further characterizing the stability of the learned representations and their transferability across different data distributions. Second, some downstream tasks, particularly ICI response prediction, were limited by relatively small sample sizes. Furthermore, the current framework integrates taxonomic composition and functional pathway abundance, providing opportunities for further incorporating strain-level functional differences, microbial interactions, and host-related factors. Finally, the associations between the key microbiome features identified by the model and clinical phenotypes are based primarily on computational analyses, and direct biological evidence supporting their potential roles and underlying mechanisms remains limited. Future work could integrate strain-level microbiome features and host-related data, together with mechanistic studies, to further assess the biological significance of these features and elucidate their potential relationships with clinical phenotypes.

Overall, we believe that this work provides several insights for future research on microbiome foundation models. First, jointly learning taxonomic and functional pathway information offers an alternative modeling strategy for microbiome representation learning. Second, the transferability demonstrated by MetaAlign across multiple clinical classification tasks and host age prediction supports the use of large-scale metagenomic pretraining to learn reusable representations for predicting diverse clinical phenotypes, rather than training separate prediction models from scratch for each phenotype. This provides a methodological basis for applying microbiome foundation models across different clinical research settings. Finally, some key microbiome features identified through interpretability analyses were consistent with findings from previous biological studies, providing leads for further investigating the associations of microbiome features with disease states, treatment responses, and host age.

## Methods

### Data preprocessing

We obtained human gut metagenomic data from curatedMetagenomicData version 3 (cMD3)^[5]^ and retained samples derived from stool. We extracted species-level taxonomic abundances and functional pathway abundances as two input modalities. Features with zero abundance across all samples were removed, and features detected in at least 10% of samples were retained. After filtering, the dataset comprised 21,024 samples, with 192 species-level bacterial features in the taxonomic modality and 6,014 functional pathway features in the pathway modality. All experiments used five-fold cross-validation. In each fold, the data were divided into training and validation sets, with downstream tasks following the same fold assignments established during pretraining. We represented the taxonomic and pathway data as separate abundance matrices, *X*^(*m*)^, each with dimensions *N × M*_*m*_, where *N* denotes the total number of samples and *M*_*m*_ denotes the number of features in modality *m*. Here, *m* denotes either the taxonomic modality (tax) or the pathway modality (path). To adjust the numerical scales of the two modalities, we multiplied taxonomic relative abundances by 100 and pathway abundances by 10.

Inspired by the discretization strategies used to represent inputs in language models, we converted continuous abundance values into discrete abundance bins (Fig. 1b). Specifically, we estimated quantile boundaries separately for each modality using non-zero abundance values in the training set and applied the resulting boundaries unchanged to the corresponding validation set. Each modality was discretized into 100 abundance bins. For feature *j* in modality *m* of sample *i*, the bin index, 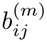, was determined from its scaled abundance value and the corresponding bin boundaries.

We generated tokens for features with non-zero abundances. Each token comprised a feature index and its corresponding abundance-bin index, defined as 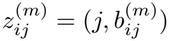. This representation jointly encodes feature identity and abundance level, providing a unified token-based representation for taxonomic and functional information. We constructed separate token sequences for the two modalities and prepended a learnable [CLS] token to each sequence to obtain sample-level representations. Because the number of non-zero features varied across samples, we padded sequences within each batch and used padding masks to exclude padded positions from attention computations.

### MetaAlign pretraining

As shown in Fig. 1c, MetaAlign is a transformer-based dual-branch framework for microbiome representation learning. The two branches use independent feature embedding tables, abundance-bin embedding tables, and transformer encoders. For each token in modality *m*, the model retrieves its corresponding vectors from the feature and abundance-bin embedding tables. After separate LayerNorm operations, the two vectors are added element-wise to obtain the input representation:

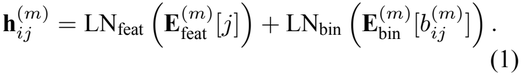

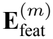 and 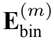 denote the feature and abundance-bin embedding, respectively. We use the encoder output corresponding to the [CLS] token as the sample-level representation, denoted by **h**_*i*,tax_ and **h**_*i*,path_. For downstream tasks, we concatenate the representations from the two branches to obtain the joint microbiome representation:

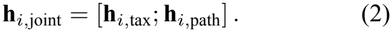

Each branch has a hidden dimension of 512, yielding a joint representation of 1,024 dimensions after concatenation. In the dual-branch pretraining module, we use masked abundance prediction as an optimization objective (Fig. 1c). For each sample, we mask a random subset of non-zero features in the taxonomic and funcational pathway embeddings and train the corresponding branch to predict the original abundance bins of the masked features. Each branch uses an independent prediction head to map the encoder outputs to abundance-bin classes. *ℳ* ^(*m*)^ denote the set of masked positions in modality *m*, and let 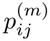 denote the predicted probability assigned to the true abundance bin. We calculate the masked prediction loss for each modality using cross-entropy (the loss is calculated at masked positions):

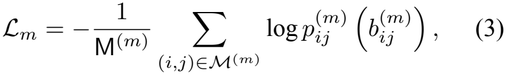

with *m∈ {* tax, path *}*.

In the taxonomy-guided alignment module, taxonomic representations serve as targets to guide pathway representations into a shared latent space (Fig. 1c). We project the taxonomic representations into a lower-dimensional alignment space using a bias-free linear layer with orthogonal initialization. The taxonomic projector remains frozen during training and generates fixed alignment targets. Meanwhile, a trainable projection network transforms pathway representations into the corresponding aligned representations. Both projectors comprise linear transformations, LayerNorm, GELU activation, and dropout. We then apply L2 normalization to the projected representations of the two modalities, denoted by **z**_*i*,tax_ and 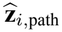, respectively. We define the unidirectional alignment loss using cosine distance:

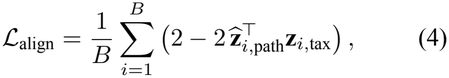

where *B* denotes the batch size.

The overall pretraining objective is defined as

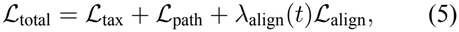

where *λ*_align_(*t*) denotes the weight assigned to the alignment loss at epoch *t*. Its maximum value is set to 0.05, with a warm-up period of 10 epochs to gradually introduce the cross-modal alignment constraint.

### Downstream fine-tuning

For downstream tasks, we initialized the model with the pretrained MetaAlign parameters from the corresponding cross-validation fold and jointly fine-tuned the dual-branch encoder and task-specific prediction head. The encoder extracted the [CLS] representations from the taxonomic and functional pathway branches, which were concatenated to form a 1,024-dimensional joint representation. A multilayer perceptron (MLP) prediction head mapped this representation to task-specific outputs. During fine-tuning, we optimized the model solely for the downstream task without applying the cross-modal alignment loss used during pretraining. All downstream tasks followed the five-fold cross-validation splits established during pretraining.

For classification tasks, we used cross-entropy loss with logits. For regression tasks, we used mean squared error (MSE) loss. We optimized model parameters using Adam with a learning rate of 1*×* 10^*−*4^ and a weight decay of 1*×* 10^*−*5^. Each task was trained for up to 50 epochs. At the end of each epoch, we evaluated the model using the prespecified task-specific selection metric and saved the checkpoint with the best performance.

### Performance evaluation

For downstream classification tasks, we used the AUC to assess the model’s ability to discriminate between classes and the AUPRC to evaluate its performance in identifying positive samples. Precision measures the proportion of true positive samples among all predicted positive samples, whereas recall measures the proportion of actual positive samples correctly identified by the model. For downstream regression tasks, we used the Pearson correlation coefficient, the *R*^2^ and the Spearman rank correlation coefficient to assess the agreement and correlation between predicted and observed values. The Pearson correlation coefficient measures the strength of the linear relationship between predicted and observed values. The *R*^2^ quantifies the proportion of variance in the target variable explained by the model. The Spearman rank correlation coefficient evaluates the monotonic relationship between predicted and observed values based on their ranks.

MGM is a foundation model for microbiome analysis that employs transformer-based autoregressive pretraining to learn contextualized representations of microbial community compositions from large-scale microbiome datasets^[12]^. Building on this model, we developed two unimodal baseline models, MGM-Taxonomy and MGM-Pathways, to learn representations of microbial taxonomic features and functional pathway features, respectively. Both models were trained on the same pretraining dataset as MetaAlign and evaluated on the same downstream tasks.

### Microbiome representation analysis

#### t-SNE visualization

For representation analysis, the raw microbiome inputs comprised taxonomic features, functional pathway features, and their concatenation. We collected the latent representations from the validation sets across the five folds of cross-validation. Each feature matrix underwent independent standardization, followed by principal component analysis (PCA) when the feature dimension exceeded 50, reducing it to 50 dimensions while retaining the original dimensionality for matrices with 50 or fewer features. The processed features were then projected into a two-dimensional space using t-SNE to visualize sample distributions before and after encoding (Fig. 2a). t-SNE constructs probability distributions of pair-wise sample similarities in the high-dimensional and the low-dimensional embedding space, and obtains the two-dimensional embedding by minimizing the Kullback–Leibler (KL) divergence between these distributions. The optimization objective is defined as follows:

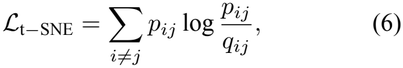

where *p*_*ij*_ and *q*_*ij*_ denote the similarity probabilities between samples *i* and *j* in the high-dimensional space and the low-dimensional embedding space.

#### Procrustes analysis

Procrustes analysis^[21]^ was used to assess the geometric consistency of sample configurations between the raw input space and the latent representation space (Fig. 2b). For each modality *m*, the raw features first underwent a log(1 + *x*) transformation. Both the transformed raw input features and latent representations were then standardized feature-wise. PCA reduced each standardized matrix to its first two principal components, yielding two-dimensional sample coordinate matrices, denoted by **P**^(*m*)^ and **Q**^(*m*)^, respectively.

To eliminate differences in translation and overall scale, both coordinate matrices were centered and normalized by their respective Frobenius norms:

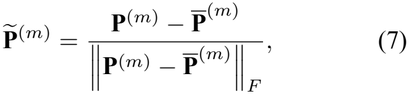

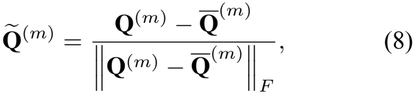

where 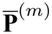 and 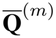 denote the matrices obtained by broadcasting the column-wise mean vectors of the corresponding coordinate matrices across rows, and *∥· ∥*_*F*_ denotes the Frobenius norm. Singular value decomposition was then used to determine the optimal orthogonal rotation matrix **R**^(*m*)^ that minimizes the squared residual between the two sample configurations:

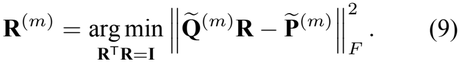

The Procrustes disparity was calculated to quantify the discrepancy between the rotated latent coordinates and the original feature coordinates:

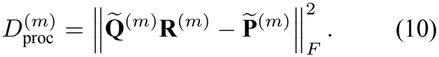

#### Correlation analysis

Pairwise cosine similarity was used to quantify the preservation of inter-sample relationships in the latent representations (Fig. 2c). For each modality *m*, cosine similarity matrices were independently derived from the original feature matrix **X**^(*m*)^ and the corresponding latent representation matrix **H**^(*m*)^:

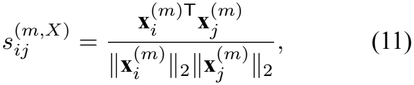

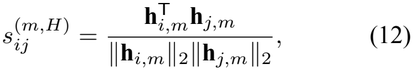

where 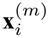 and **h**_*i,m*_ denote the feature vectors of sample *i* in the original feature space and latent representation space, respectively. The non-diagonal upper-triangular elements of the two similarity matrices were extracted to form vectors **v**^(*m,X*)^ and **v**^(*m,H*)^, thereby excluding self-similarities and redundant sample pairs.

Pearson and Spearman correlation coefficients were calculated:

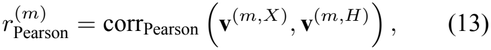

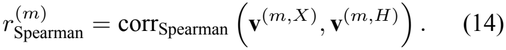

Pearson correlation quantifies the linear correspondence between pairwise similarities in the original feature space and latent representation space, whereas Spearman correlation assesses the concordance of their rank orderings.

The correlation analysis was repeated across different sampling proportions. At each proportion, samples were randomly selected without replacement, and the corresponding submatrices of the original and latent similarity matrices were used to recalculate both correlation coefficients. The mean and standard deviation of the resulting correlation coefficients were calculated.

### Model interpretation

To characterize the attention patterns of the model during microbiome representation learning, we extracted the multi-head self-attention weights from each Transformer layer. In both the taxonomic and functional pathway branches, features with non-zero abundances were encoded as tokens, and a [CLS] token was prepended to each sequence. We then extracted the attention weights from the [CLS] token to each feature token for every attention head, applying masks to padding positions to exclude invalid tokens. The attention weights were averaged across all heads and transformer layers to obtain an attention score for each feature in each sample. The attention scores and occurrence counts of each feature were aggregated by sample label and combined across cross-validation folds to calculate overall and class-specific mean attention scores. Finally, the aggregated attention scores of the taxonomic and functional pathway modalities were compared in a bar plot (Fig. 3c). We also selected the top *n* features ranked by mean attention score and visualized the raw abundances of taxonomic features across samples in heatmaps (Fig. 3d and Fig. 4b), along with the attention scores of functional pathway features in a bubble plot (Fig. 3e).

For the age prediction regression task, we used IG to quantify the contributions of microbiome features to model predictions. Because the model discretizes raw abundances and encodes them as token embeddings, attribution was computed in the embedding space and mapped back to the corresponding taxonomic or functional pathway features using token IDs. A zero vector was used as the baseline embedding, and gradients were evaluated at multiple points along the linear path between the baseline and the input embedding. At each integration point, the gradient of the target model output with respect to the token embedding was computed and integrated along the path to estimate the contribution of the input embedding relative to the baseline. The integrated gradients were multiplied by the difference between the input and baseline embeddings, and the attribution values were summed across embedding dimensions to obtain signed attribution scores for individual features. These scores were mapped back to the original features using token IDs, and the results from all cross-validation folds were aggregated. The mean absolute attribution value across samples was then calculated for each feature to quantify its overall importance and rank the features. In the resulting beeswarm plot (Fig. 5c), each point represents the attribution value of a feature in a sample, with the horizontal position indicating the signed attribution value and the color representing the raw feature abundance. Positive attribution values indicate that a feature increases the model output, whereas negative values indicate that it decreases the output.

### Computational resources and software

All models in this study were implemented in Python (version 3.11.15) using PyTorch (version 2.5.1, CUDA 12.1). Model training and inference were performed on an NVIDIA GTX 1080 Ti GPU (24 GB). NumPy (version 2.4.6) and Pandas (version 2.3.3) were used for data processing. Scikit-learn (version 1.8.0) was used for machine learning model evaluation and classification analyses. Transformers (version 5.16.1) was used for transformer-based model components. Matplotlib (version 3.11.0) and Seaborn (version 0.13.2) were used to generate plots and figures.

## Data availability

The metagenomic data analyzed in this study were obtained from curatedMetagenomicData version 3 (cMD3), a publicly available resource accessible through Bioconductor (https://doi.org/10.18129/B9.bioc.curatedMetagenomicData). Our code is available as an open-source repository on GitHub at https://github.com/RanSuLab/MetaAlign.

## Acknowledgements

This research is supported by National Natural Science Foundation of China (62633016 and 62672341)

